# *NdAG1* but not *NdAG2* inactivation induced ovule-to-flower switch in *Nigella damascena*

**DOI:** 10.64898/2026.12.11.773315

**Authors:** Carmine Claudot, Alexandre Roudaut, Martine Le Guilloux, Catherine Damerval, Natalia Conde e Silva, Yves Deveaux

## Abstract

Flower organ diversity has provided significant advantages for reproductive success, including pollination efficiency and pollen selection. Molecular mechanisms behind flower morphogenesis have been thoroughly explored, from which the ABC(D)E model of floral organ identity has been established in angiosperm. Accordingly, determination of reproductive organ identity and development (*i.e.*, stamens, carpels, and ovules) involved genes belonging to the AGAMOUS (AG) subfamily. In angiosperms, a major duplication has led to the AG and the AG-like 11 (AGL11) lineages. However, Ranunculaceae species, such as *Nigella damascena*, possesses no *AGL11* ortholog but instead two *AG* homologs, namely *AG1* and *AG2* originating from a clade specific duplication. Here, we investigate NdAG1 and NdAG2 functions in *N. damascena* carpel and ovule development. NdAG1 seems to be necessary and sufficient to establish stamen and carpel identity, as well as ensuring meristem determination, while both NdAG1 and NdAG2 have specific functions in ovule and gynoecium development. Notably, the inactivation of *NdAG1* leads to a spectacular conversion of ovule into flower. Thus, genes of the AG subfamily can have divergent evolutionary scenarios but their functions remain essential for the development of carpels and ovules.

**HIGHLIGHT:** In the Ranunculaceae *Nigella damascena*, NdAG1 functions in meristem determination, stamen and carpel identity, and prevents ovule conversion into flower, while NdAG2 functions in ovule and gynoecium development.

## INTRODUCTION

Flower innovation has provided a significant advantage for plant reproduction, including pollination efficiency and fostering seed protection. Typical flower is composed of four different organ types: the two outermost organs namely sepals and petals, form the perianth, whereas inward, stamens and carpels form the reproductive organs. Carpel, which encloses ovules within an ovary, is a major innovation of flowering plants, offering supplementary protective layers around the megaspore. The female reproductive organ, the gynoecium, can be uni- or multicarpellate, the latter being made of fused (*i.e.*, syncarpous) or free (*i.e.*, apocarpous) carpels. Syncarpy, that can occur congenitally or post-genitally, is thought to be a key aspect of carpel innovation (Endress, 2011). Syncarpy has likely evolved multiple times independently from a free carpel in the ancestral flower (Endress, 2001; Armbruster *et al*., 2002; Soltis, 2005; Rudall *et al*., 2011; Sauquet *et al*., 2017). For instance, while occurrence of a gynoecium with fused carpels suggests that the latter represents the ancestral condition for monocots, syncarpy evolved twice from apocarpy in Ranunculales, being acquired in the ancestor of Papaveraceae and only in the *Nigella* genus within Ranunculaceae (Sokoloff *et al*., 2013; Carrive *et al*., 2020; Becker *et al*., 2023). The outer integument of ovule is also considered a key innovation in angiosperms. Ovule primordium and placentation originate from the inner tissue of the gynoecium called the carpel margin meristem (Endress, 2011; Reyes-Olalde *et al*., 2013; Cucinotta *et al*., 2014). During morphogenesis, ovules develop one or two integuments (unitegmic and bitegmic, respectively) that extend from the chalaza to surround the nucellus, which encloses the megaspore. Disruption of integument growth often affects female gametophyte development and can be associated with reduced fertility(Klucher *et al*., 1996; Baker *et al*., 1997; Skinner *et al*., 2023).

Evolution of molecular networks governing these processes is the main source of flower diversity. Gene duplications followed by sub-/neo-functionalization or duplicate losses play an important role in this diversification although functional convergence or redundancy may buffer this evolutionary processes. The ABCE genetic model for floral organ identity has been initially established based on developmental genetic studies in *Arabidopsis thaliana* and *Antirrhinum majus* (Coen and Meyerowitz, 1991; Theissen and Saedler, 2001; Melzer *et al*., 2009). Most of the genes involved in this model encode proteins of the MADS-domain transcription factor family that have evolved in different functional classes (Nam *et al*., 2003; Litt and Kramer, 2010). Concerning ovule identity, this model was later extended to identify C class genes with an ovule-specific profile as class D (Colombo *et al*., 1995; Theissen *et al*., 2016). Accordingly, the coordinated activity of class C, D and E genes determine carpel and ovule identity and development. MADS-box transcription factor genes are regulated by the floral meristem identity gene, LEAFY (LFY) to allow the flower patterning (Moyroud *et al*., 2010; Wagner and Meyerowitz, 2011). Notably, LFY plays a major role in inducing the C class gene *AGAMOUS (AG)* to promote floral meristem termination by suppressing the expression of the stem cell maintenance gene *WUSCHEL (WUS)* (Lohmann *et al*., 2001; Nardmann and Werr, 2012).

The AG subfamily, that include both class C and D genes, has undergone a first duplication in the common ancestor of angiosperms, giving rise to the SEEDSTICK (STK)/AGAMOUS-Like 11 (AGL11) lineage and the AG lineage. A second duplication of the latter gave rise to the euAG/FARINELLI (FAR) and SHATTERPROOF (SHP)/PLENA (PLE) lineages in the ancestor of core eudicots (Kramer *et al*., 2004; Dreni and Kater, 2014). In *A. thaliana*, AG is involved in sexual organ identity and floral meristem termination, whereas SHP1 and SHP2 are implicated in carpel identity and specify ovule identity together with AG and STK (Lenhard et al., 2001; Favaro et al., 2003; Pinyopich et al., 2003). Moreover, SHP paralogs have acquired a specific function in fruit dehiscence and STK in seed abscission in this species (Liljegren *et al*., 2000). In contrast, in *A. majus*, it is PLE, the homolog of SHP, that specifies stamen and carpel identity and confers floral meristem determination, whereas FAR, the homolog of AG, functions in pollen and anther development (Davies *et al*., 1999; Causier *et al*., 2005). The mechanisms of ovule integument initiation and development, which seems to be conserved in angiosperms, also involves genes of the AG lineage (Arnault *et al*., 2018). For instance, in Arabidopsis and tomato, genes of the AG lineage interact with genes that control ovule fate including *INNER NO OUTER* (*INO*), the only YABBY gene expressed in ovules, which is essential for outer integument development (Villanueva *et al*., 1999; Wu *et al*., 2024). In summary, while AG subfamily functions are indispensable for the identity and development of stamen and carpel/ovule in angiosperms, the functional evolution of the *AG* related genes follows a clade-specific trajectory.

In the Ranunculales order that is the sister group to all other eudicots, the Ranunculaceae appears to be a family with two paralogs in the AG lineage, namely *AG1* and *AG2*. In contrast, the STK/AGL11 lineage, while present in most other families of Ranunculales, appears to be lacking in Ranunculaceae (Kramer *et al*., 2004). Therefore, species of this family offer a particularly interesting context to better understand the functional evolution of the AG lineage genes as central members of the network controlling the identity and development of the carpel (fused/unfused) and ovule in the flower. Yet, data are still scarce in the family since functional evidence has only been obtained in *Thalictrum thalictroides* so far (Galimba *et al*., 2012; Galimba and Di Stilio, 2015).

Here, we address this question in *Nigella damascena,* a species with a syncarpous gynoecium resulting from post-genital fusion of ovaries, anatropous bitegmic ovules in axile placentation, and with free style and stigma (Endress, 1982; Goncalves *et al*., 2013). At maturation, the gynoecium forms a large inflated capsule with seeds after fertilization. Using our inbred line JB15, we used transient inactivation of *NdAG1* and *NdAG2* by Virus Induced Gene Silencing (VIGS) to analyze the phenotypic consequences depending on the flower developmental stages at inactivation. We found that in *N. damascena*, NdAG2, that is specific to carpel and ovule, is primarily involved in carpel and ovule development rather than identity. As anticipated for a C-class gene, NdAG1 is involved in stamen and carpel identities as well as meristem termination. Surprisingly, *NdAG1* inactivation results in a spectacular conversion of ovule into floral meristems, suggesting also a function in regulating ovule identity.

## MATERIALS AND METHODS

### Plant material and growth conditions

An inbred line of *Nigella damascena* (JB15, seven generations of selfing of a heterozygous plant from a commercial seed lot of Royal-Fleur) has been used to conduct all the experiments. Plants were grown in pots filled with soil in a growth chamber at 24°C during the day and 16°C at night with 16-hours light/ 8-hours dark photoperiod. Plants at bolting stage were used for the VIGS experiment.

### In situ hybridization

*N. damascena* floral buds 0.5-0.6 cm wide were sampled in a 3.7% FAA solution and processed using the protocol described previously (Goncalves *et al*., 2013). Primers used to obtain the probes are available in Supplementary Table S1. Immunodetection was performed with an anti-digoxigenin antibody (Merck, # 11 093 274 910) and revealed for 48h and 72h for *NdAG1* (REFNigelle_008062, (Deveaux *et al*., 2021)) and *NdAG2* (REFNigelle_068394) probes respectively. Negative controls are realized with sense probe in the same conditions. Slides were observed using the Nikon AZ100 Macroscope in differential interference contrast mode (DIC).

### Virus Induced Gene Silencing constructs

The sequences of *NdAG1* and *NdAG2* 3’-ends (Supplementary Fig. S1, Supplementary Table S1) were amplified by PCR from cDNA obtained from young *N. damascena* stamens and carpels respectively, and introduced in *pGEM-T* using the T4 DNA ligase (Promega). We then used BamHI/SalI to digest the *NdAG1* fragment from *pGEM-T*, which is compatible with a ligation with a BamHI/XhoI digested *pTRV2* (PYL156, AddGene) vector. *NdAG2* fragment was cloned using KpnI/XhoI. *PHYTOENE DESATURASE* (*PDS*, REFNigelle_069265) target sequence was cloned to *pTRV2* constructs as an efficiency control for floral bud sampling in gene expression quantification. *Nigella PDS* homolog was identified by blasting *PDS* sequence from *Triticum aestivum* (FJ517553.1, NCBI), *Solanum lycopersicum* (M88683.1, NCBI) and *Nicotiana benthamiana* (EU165355.1, NCBI) to *Nigella damascena* floral transcriptome (Deveaux et al. 2021). 5’-end sequence was amplified and cloned with XbaI/BamHI restriction sites in *pTRV2*, *pTRV2-AG1* and *pTRV2-AG2*. All the constructs were purified by Miniprep Plasmid Nucleospin (Macherey-Nagel) and validated by sequencing. Primers used in this study are available in Supplementary Table 1.

*Agrobacterium tumefaciens* strain GV3101 were electroporated with either the *pTRV1* (PYL192, AddGene), empty or recombinant *pTVR2* vectors as described previously (Gonçalves *et al*., 2013).

### Plant inoculation

The *Agrobacterium* inoculations were achieved by injecting 300 µL of a mixture of equal volume of *pTRV1* and *pTRV2* recombinants *Agrobacterium* suspensions in plant stems. The experiments were performed on bolting plants with stem size ranging from 0.5 to 20 cm evenly distributed between tested constructs, corresponding to different bud developmental stage. To perform detailed phenotypic analyses of the gene inactivation, 120 plants were treated with empty *pTRV2*, 53 with *pTRV2-AG1* and 100 with *pTRV2-AG2*. For molecular validation and histological studies of closed buds, constructs bearing PDS were used to collect only silenced flower (white color). Hence, 220 plants were treated with *pTRV2-PDS*, 222 with *pTRV2-PDS-AG1*, and 216 with *pTRV2-PDS-AG2*.To facilitate reading, *pTRV2* and *pTRV2-PDS* are referred to as Mocks*, pTRV2-AG1* and *pTRV2-PDS-AG1* as AG1-VIGS, and *pTRV2-AG2* and *pTRV2-PDS-AG2* as AG2-VIGS. Phenotypic observations took place throughout plant flowering independent of the flower position on the stem.

### Ovule phenotype analysis

A dozen of gynoecia of Mock and of AG2-VIGS plants were opened under the binocular magnifier Stemi 305 Zeiss equipped with an Axiocam 105 color camera to observe the ovules.

Gynoecia and capsules from flowers at anthesis to a week after fertilization were harvested from untreated, Mocks and AG2-VIGS plants and fixed in ethanol/acetate (75%:25%) solution overnight. The ethanol/acetate solution was changed and incubated one more day. Then, the samples were incubated overnight in chloral hydrate (2.7 g/v, 75% H_2_0, 25% glycerol) solution. Ovules and young seeds were extracted and mounted in chloral hydrate solution on a slide. Untreated gynoecium was peeled and mounted in glycerol 30% to illustrate the presence of hair on the epidermis.

For toluidine blue staining, five 0.7-0.8 cm buds were sampled from the terminal flower of Mocks, AG1-VIGS and AG2-VIGS three weeks after inoculation. Gynoecia 0.5cm wide were harvested after anthesis from controls and each VIGS constructs. Both buds and gynoecia were cut in halves longitudinally and fixed in 3.7% Formalin-Aceto-Alcohol (FAA) solution under vacuum for 2 hours on ice. The samples were processed for toluidine blue staining using a protocol adapted from (Strable *et al*., 2020) as following. The sectioning was achieved using the Leica RM2155 Microtome set to 8 µm sections either transversally or longitudinally. The sections were left to dry on Superfrost Plus Gold glass slides (Epredia) at 42°C overnight and kept at 4°C until further treatment. After deparaffination and rehydration, 0.05% Toluidine Blue was added on the slides. The slides were rinsed in 1 hour in several water baths and mounted in 30% glycerol. All slides were observed with the Nikon AZ100 Macroscope and a Nikon DS-Ri1 camera.

### Floral organ and bud sampling

For floral meristem gene analysis, four floral buds of untreated plants with diameter of less than 0.5cm were fast frozen in liquid nitrogen for molecular analysis after removing most of the bracts and stored at -80°C for RT-qPCR analysis. For *NdAG1* and *NdAG2* expression profiles in developing floral organs, four 0.8cm floral buds were dissected on ice to isolate the different floral organs and frozen in liquid nitrogen before storage at -80°C. For VIGS analysis, white floral buds around 0.7-0.8 cm of diameter were harvested from the terminal flower three weeks after VIGS treatment. Ovaries or organs at corresponding position were dissected from those buds and fast frozen in liquid nitrogen and stored at -80°C.

### RNA extraction and reverse transcription

Frozen ovaries were shred using the TissueLyser II (Qiagen) for 3x 30 seconds at 30 Hz. The tissues were maintained frozen throughout the procedure to limit RNA degradation. Polyvinylpyrrolidone (Thermo Fisher Scientific) was added to shredded tissues to precipitate carbohydrates. The RNA extraction was achieved using a TRIzol ([LIFE TECHNOLOGIES, # 15596018](https://www.ugap.fr/laboratoire-1/reactifs-gauss-129625/biologie-moleculaire-129626/extraction-de-l-adn-129627/trizol-reagent-200-ml-p3644054#supplier)) and chloroform: isoamyl alcohol (24:1) extraction. The RNAs were precipitated from the aqueous supernatant using one volume of isopropanol and resuspended in 10 mM RNase-free Tris pH=7.5. The samples underwent a second precipitation with 3 mM sodium acetate and three volumes of cold absolute ethanol to obtain high quality RNA for quantitative RT-PCR analysis. The RNA pellets were resuspended in 10 mM RNase-free Tris pH=7.5. After quantification using the Nanodrop, the RNAs were conserved at -20°C for short term storage and -80°C for long term storage.

### Real-Time qPCR

Using *Arabidopsis* sequences, we found one *WUS* (REFNigelle_062319), two *INO* (*NdINO1* (REFNigelle_040977) and *NdINO2* (REFNigelle_032564) and two *LFY* orthologs (*NdLFY1* (REFNigelle_039534) and *NdLFY2* (REFNigelle_006439)) in *Nigella transcriptome* (Deveaux *et al*., 2021). Primers with a Tm of 60°C were selected to amplify products around 100 to 150 bp-long (Supplementary Table S1).

Contaminating DNA from the RNA samples was removed using RNase-free DNase from the DNA-free kit following manufacturer protocol (Invitrogen). The reverse transcription was achieved using an oligo(dT) and the RevertAid Reverse Transcriptase kit (Thermo Fisher Scientific) with one-hour incubation at 42°C. The cDNA samples were diluted at 5 ng/µL and stored at -20°C or used for qPCR analysis. For the qPCR, 8 µL of cDNA were added to 12 µl of SsoAdvanced universal SYBR Green supermix (BioRad) per well. No Matrix Controls were done on each plate using ultrapure water instead of cDNA. The program was as follows: 95°C 15 sec, 60°C 40 sec for 40 cycles in QuantStudio 5 qPCR system (Applied Biosystems™) using the Standard curve and Melting curve program. The raw data were analyzed with the Design & Analysis Software 2.8.0 (Applied Biosystems) to obtain the Cq values. The slots were checked for one melting peak only, indicating a unique amplification product. All experiments were done with three technical replicates, discarding the Cq value when min and max were more than 0.5 Cq apart. Two references genes, *Nigella TIP41-like* (REFNigelle_054706) and *MON1* (REFNigelle_064431) homolog (Supplementary Table S1) were used but *NdTIP41* only was kept for ΔCq calculation. The two reference genes were selected by comparing the ratio of several genes supposed to be constitutively expressed in floral organs and buds. The qPCR results were analyzed according to the 2^-ΔCq^ method with an additional normalization to mock control for the VIGS experiments (2^-ΔΔCq^ method). The method is detailed in Supplementary Fig. S1. Relative quantification of target transcripts was done on 6 Mock samples, 4 AG1-VIGS and 4 AG2-VIGS samples except for *NdINO2*, which has been done with only 3 Mocks, 2 AG1-VIGS and 2 AG2-VIGS. Statistical significance was estimated with the non-parametric Wilcoxon Mann-Whitney test.

## RESULTS

### Both *NdAG1* and *NdAG2* genes are expressed in *Nigella* ovule

Genes of the C lineages have been reported to be important for carpel and ovule development. As a previous study has shown that *NdAG1* and *NdAG2* are both expressed during early carpel development (Wang *et al*., 2015), we monitored the expression of the two *Nigella AG* genes, at stage where ovules are set. Using RT-qPCR, we confirmed that both *NdAG1* and *NdAG2* are expressed in carpels while only *NdAG1* is expressed in stamen of 0.6-0.8 cm flower buds (Supplementary Fig. S2). *In situ* hybridization at similar stage showed that *NdAG1* mRNAs accumulates in carpel tissues and ovules, especially in the integument cells at the apex of the ovules (Fig. 1A-C). Regarding *NdAG2*, a homogenous signal was observed in whole ovules at this stage (Fig. 1D-F). These findings indicate that, while *NdAG2* expression appears to be specific to the ovule, *NdAG1* also seems to be involved in ovule development.

**Fig. 1:**
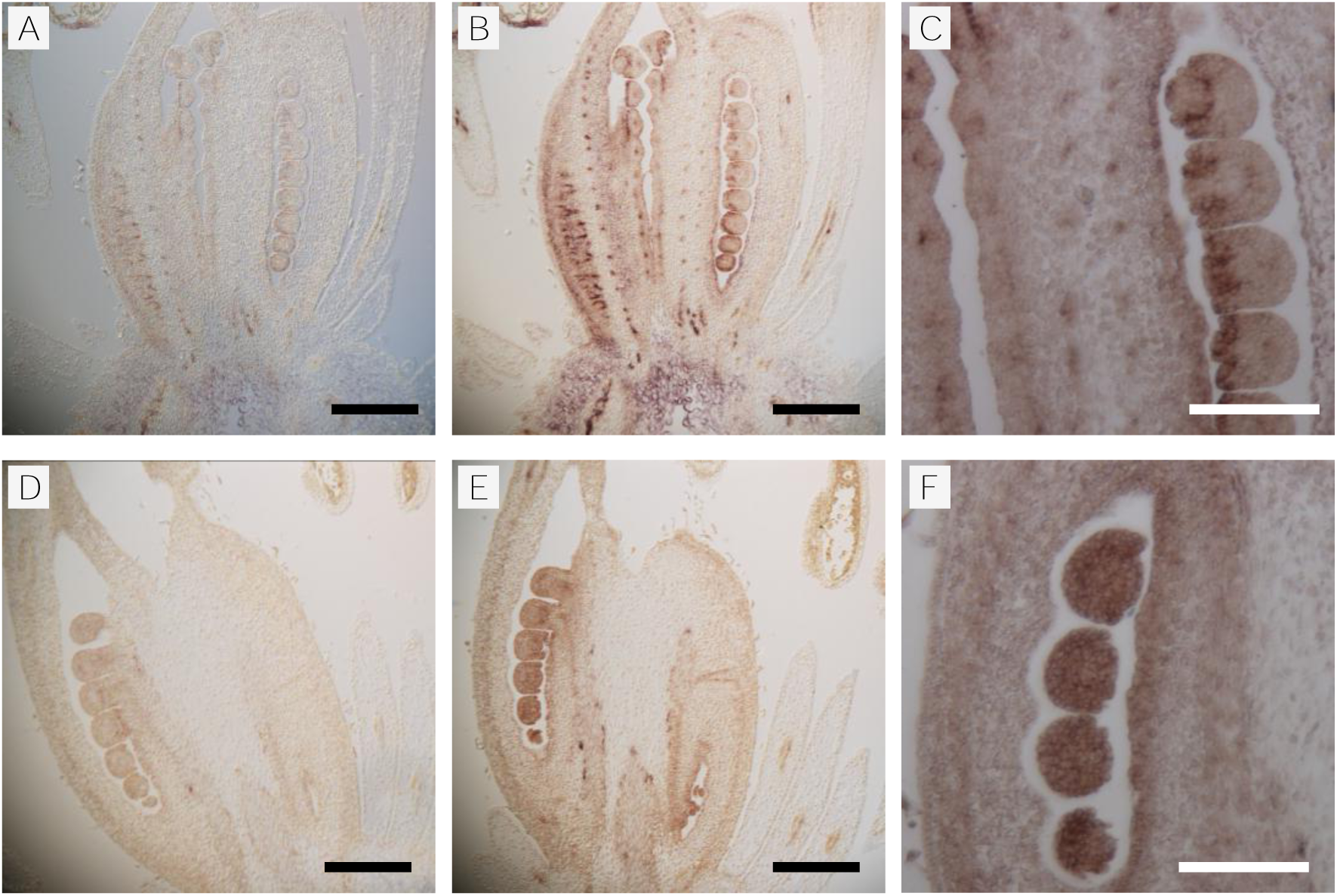
In situ hybridization of *NdAG1* and *NdAG2* probes on floral buds 0.6 cm wide. (A) *NdAG1* and (D) *NdAG2* sense probes. (B) *NdAG1* antisense probe hybridization (C) with a close-up on ovules. (E) *NdAG2* antisense probe hybridization (F) with a close-up on ovules. (A, B, D, E) Scale bar=0.5mm. (C, F) Scale bar=0.25mm. Alt.Fig. 1: *NdAG1* and *NdAG2* expression profile in carpels and ovules of *Nigella*, with subfigures labelled A to F. A and D are controls with sense probe. C and F show close-ups on ovules for *NdAG1* and *NdAG2* respectively.

### Silenced *NdAG2* plants have altered ovule development and gynoecium structure

To study the effects of *NdAG2* inactivation on *Nigella* ovule development, we performed VIGS experiments that specifically targeted *NdAG2.* For that, the divergent 3’-region between each paralog already used for the *in situ* experiments, were employed (Supplementary Fig. S1). Floral phenotypes were observed in all AG2-VIGS plants when compared to the Mock plants, from early to late floral developmental stages. Importantly, no AG2-VIGS flowers presented stamen developmental defects where only *NdAG1* is expressed, indicating there was no cross-inactivation of *NdAG1* using the AG2-VIGS construct (Fig. 2A, B). Analysis of both *NdAG1* and *NdAG2* gene expression in AG2-VIGS revealed that *NdAG2* transcripts are over ten times fewer in ovaries of AG2-VIGS compared to Mocks, whilst those of *NdAG1* significantly increased (Fig. 3A, B). Thus, the observed phenotypes could be associated with the specific inactivation of *NdAG2*.

**Fig. 2:**
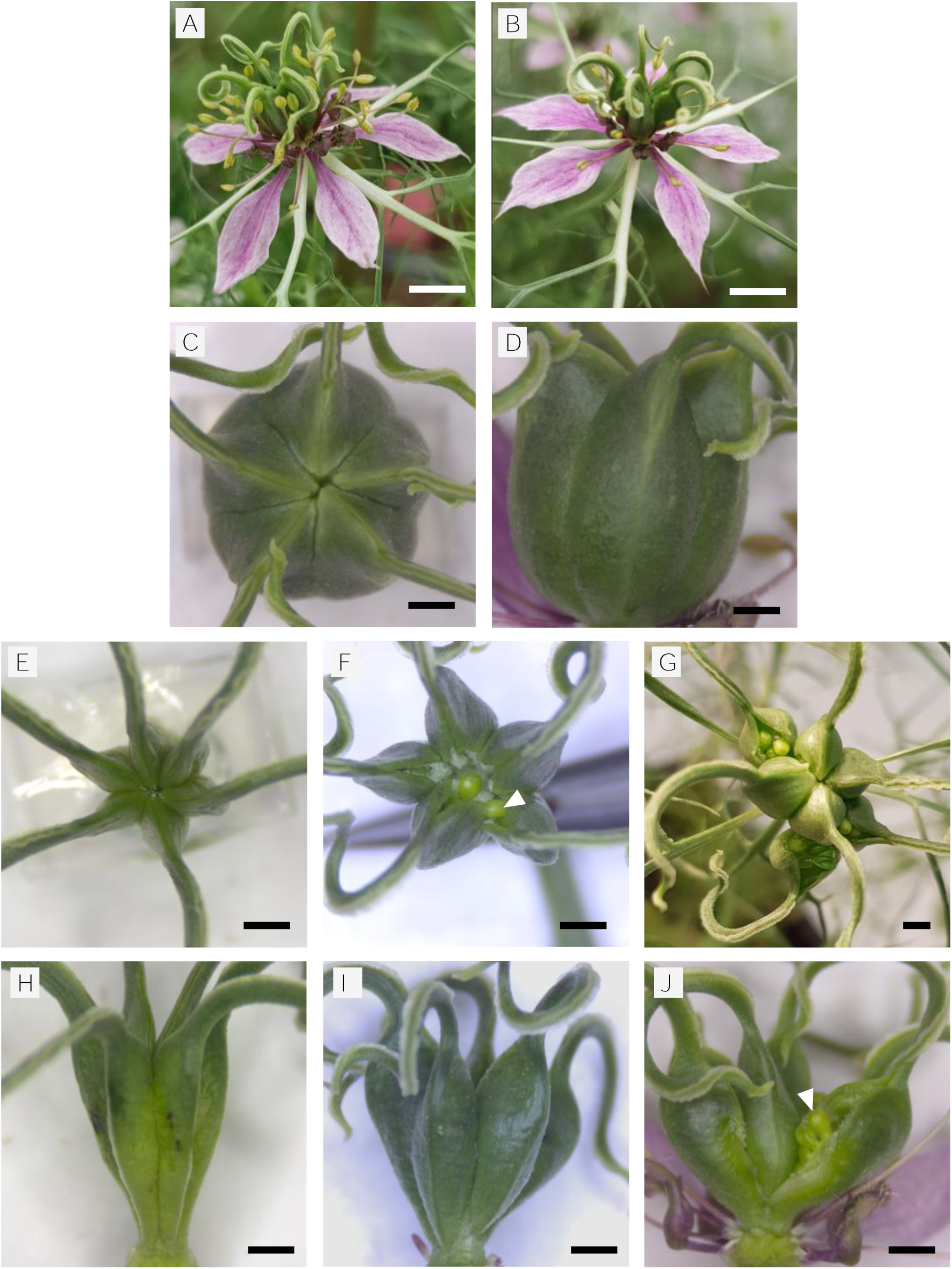
Gynoecium and fruit morphology of silenced *NdAG2* plants. (A, B) Flower phenotype of Mock (A) and AG2-VIGS plant (B). (C, D) Mock young fruits. (E, H) Weak phenotypes, (F, I) mild phenotypes and (G, J) strong phenotypes observed in AG2-VIGS fruits. (C, E-G) Top view showing the degree of carpel fusion. (D, H-J) Front view showing the shape of the ovary. Arrows point at protruding ovules. Scale bars: (A, B) 0.5cm and (C-J) 1mm. Alt.Fig. 2: Effects of AG2-VIGS on *Nigella* gynoecium morphology, with subfigures labelled A to J with A, C and D being Mocks and the rest being AG2-VIGS. A to D are above views showing the degree of carpel fusion, while E to H are side views showing the shape of the ovary.

**Fig. 3:**
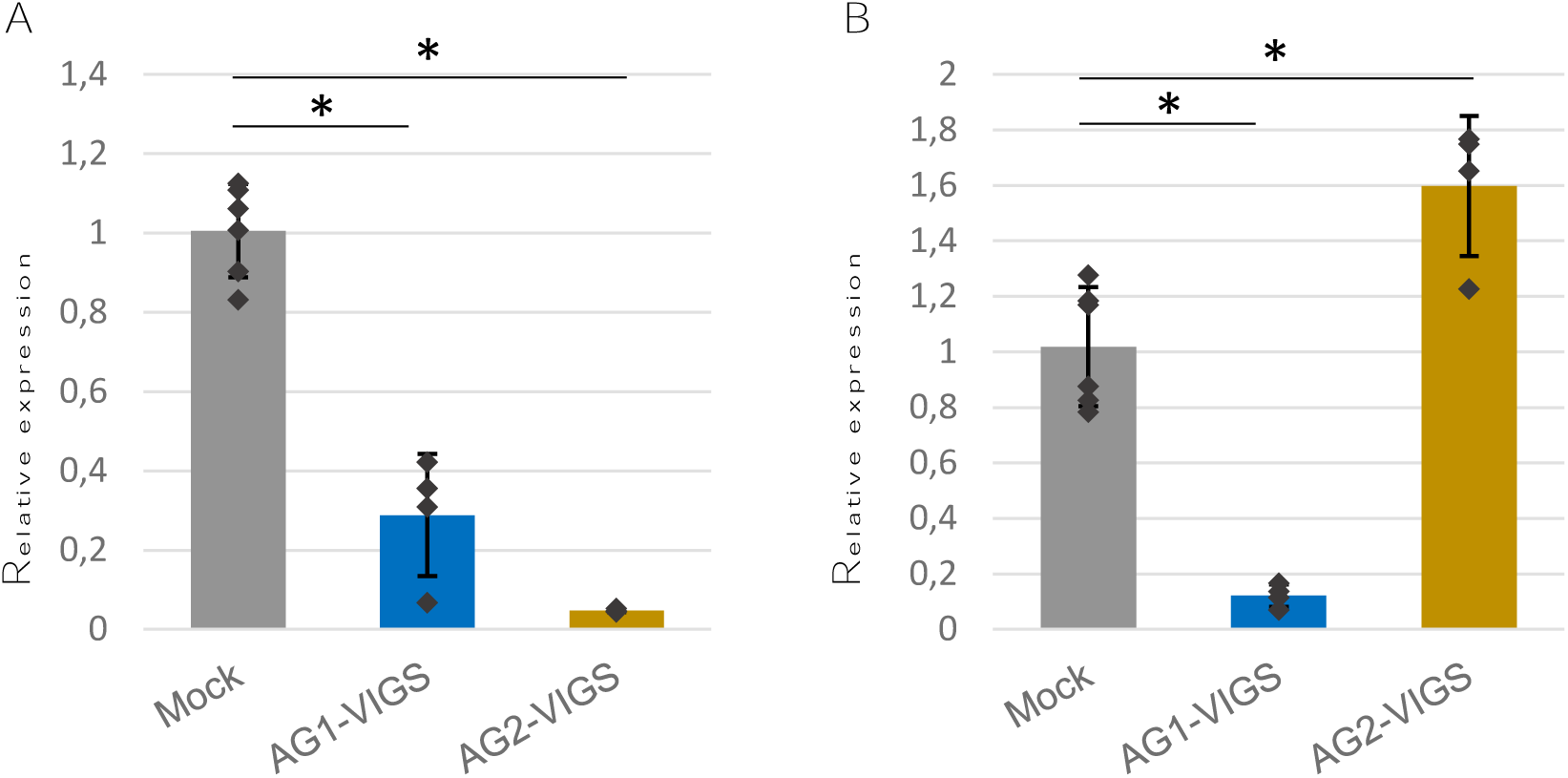
Molecular validation of AG1-VIGS and AG2-VIGS in dissected ovaries by RT-qPCR. (A) *NdAG2* and (B) *NdAG1* relative expressions in Mock (gray), AG1-VIGS (blue) and AG2-VIGS (yellow) treated plants. A total of 6 Mocks and 4 AG1-VIGS and 4 AG2-VIGS plants were used for the analysis. Relative expression was calculated with 2^-ΔΔCq^. Statistical analysis was performed using Wilcoxon Mann Whitney test: * pvalue <0.05. Alt.Fig. 3: RT-qPCR of *NdAG2* and *NdAG1* levels by 2^-ΔΔCq^ in AG1-VIGS and AG2-VIGS ovaries, with subfigures A showing significant *NdAG2* reduction in both AG2-VIGS and AG1-VIGS, and B showing significant *NdAG1* decrease in AG1-VIGS, while significantly increasing in AG2-VIGS.

All AG2-VIGS flowers showed alterations in the structure of the gynoecium with variable phenotypic penetrance (Fig. 2). We categorized the carpel phenotypes into three classes. Weak phenotypes refereed to carpels whose ovaries are thin at their base while it is swollen in control ones (Fig.2 D, H). Ovaries of these flowers seemed to be less prompt to fuse completely (Fig.2 C, E). These phenotypes were observed on the first flowers to open. In most flowers that open later on (phenotype referred to as Mild), the same features are found but the ovaries, supposed to be mostly plicate in *Nigella*, are slightly opened at the center of the gynoecium, sometimes revealing ovules (Fig. 2C, D, F, I). Strong phenotypes typically appeared in secondary flowers in which ovaries were frequently unfused and often unsealed with exposed ovules, indicating a partial loss of syncarpy and carpel margin fusion (Fig.2 C, D, G, J). These phenotypes are consistent with the expression profile of *NdAG2* that accumulates during early carpel development and in ovules (Fig. 1D-F).

To further investigate the effects of *NdAG2* inactivation on ovule development, we performed microscopy observation and histological studies. Within carpel locules of Mock plants, two rows of yellowish ovules could be observed with an axile placentation, staggered along the apico-basal axis of the gynoecium and with a normal outer integument structure (Fig. 4A, D). By comparison, the ovules of AG2-VIGS ovaries were greenish with hairy structures on the outer integument in the chalaza region (Fig. 4B, E), or displayed a naked nucellus and a disorganized growth of tissues presumably originating from the integument (Fig. 4C). Interestingly, hairy structure is a characteristic of the epidermis of wild type carpels (Fig. 4F), and its presence on the outer integument of AG2-VIGS ovules combined with the greenish color suggests that NdAG2 may inhibit the carpel identity pathway for proper ovule development.

**Fig. 4:**
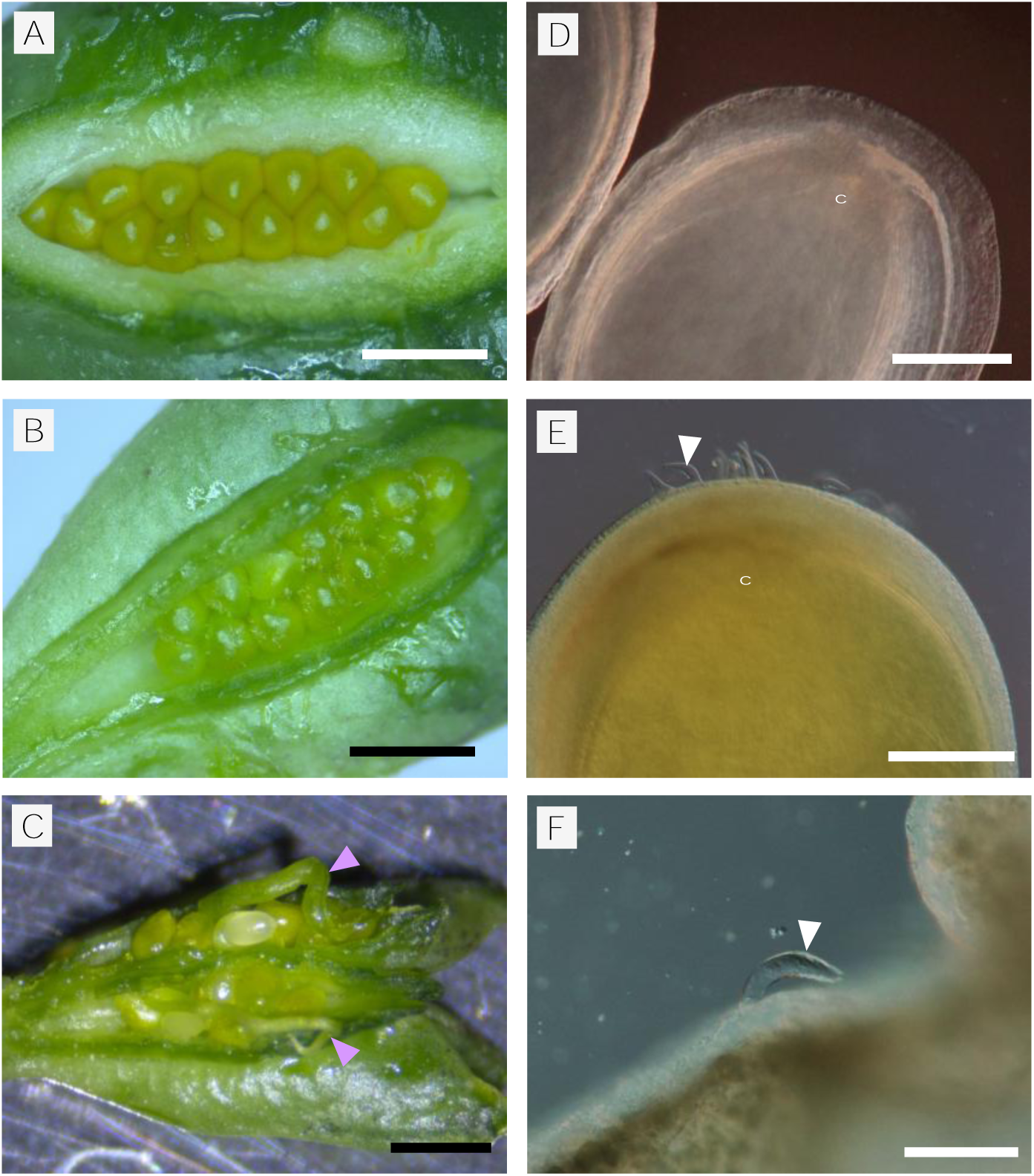
Ovule morphology of *NdAG2* silenced plants. (A-C) Observation of ovules inside the ovary, whose wall has been removed under binocular magnifier. Scale bar=2mm. (D, E) Chloral hydrate discolored ovules observed under the macroscope. Scale bar=0.25mm. (A, D) Mock plants. (B, E) Weak and (C) strong ovule phenotypes of AG2-VIGS. (F) Chloral hydrate discolored carpels of untreated plant with hair observed under the macroscope. Ectopic hair is pointed with a white arrow. c = chalaza. Scale-bar=0.1mm. Alt.Fig. 4: Effects of AG2-VIGS on *Nigella* ovule morphology. Subfigures labelled A to F, with A and D as Mocks. Emphasis is put on the hairy ovules resulting from *NdAG2* inactivation with panel F as a reference for carpel hair.

Toluidine blue staining of histological sections reveal that in gynoecium of 0.8 cm floral buds, the inactivation of *NdAG2* did not seem to affect ovule identity, as the two integuments were normally arranged on both sides of the nucellus as in the Mock (Fig. 5A, B). In flower at anthesis, Mock ovules resemble those of the untreated plants (Fig. 5C, D), while AG2-VIGS ovules lacked an outer integument or exhibited abnormal outer integument growth inside the locule (Fig. 5E-G). As a consequence, the ovules with integument abnormalities have lost their anatropous orientation. In order to confirm that the integument differentiation program is disrupted, we analyzed the relative expression profile of *NdINO1* and *NdINO2,* as markers of proper outer integument development, and observed that *NdINO1* but not *NdINO2* was significantly lower in AG2-VIGS ovaries compared to that in Mocks (Fig. 6A, Supplementary Fig. S3). Overall, our data indicate that ovule development is impaired in AG2-VIGS flowers.

**Fig. 5:**
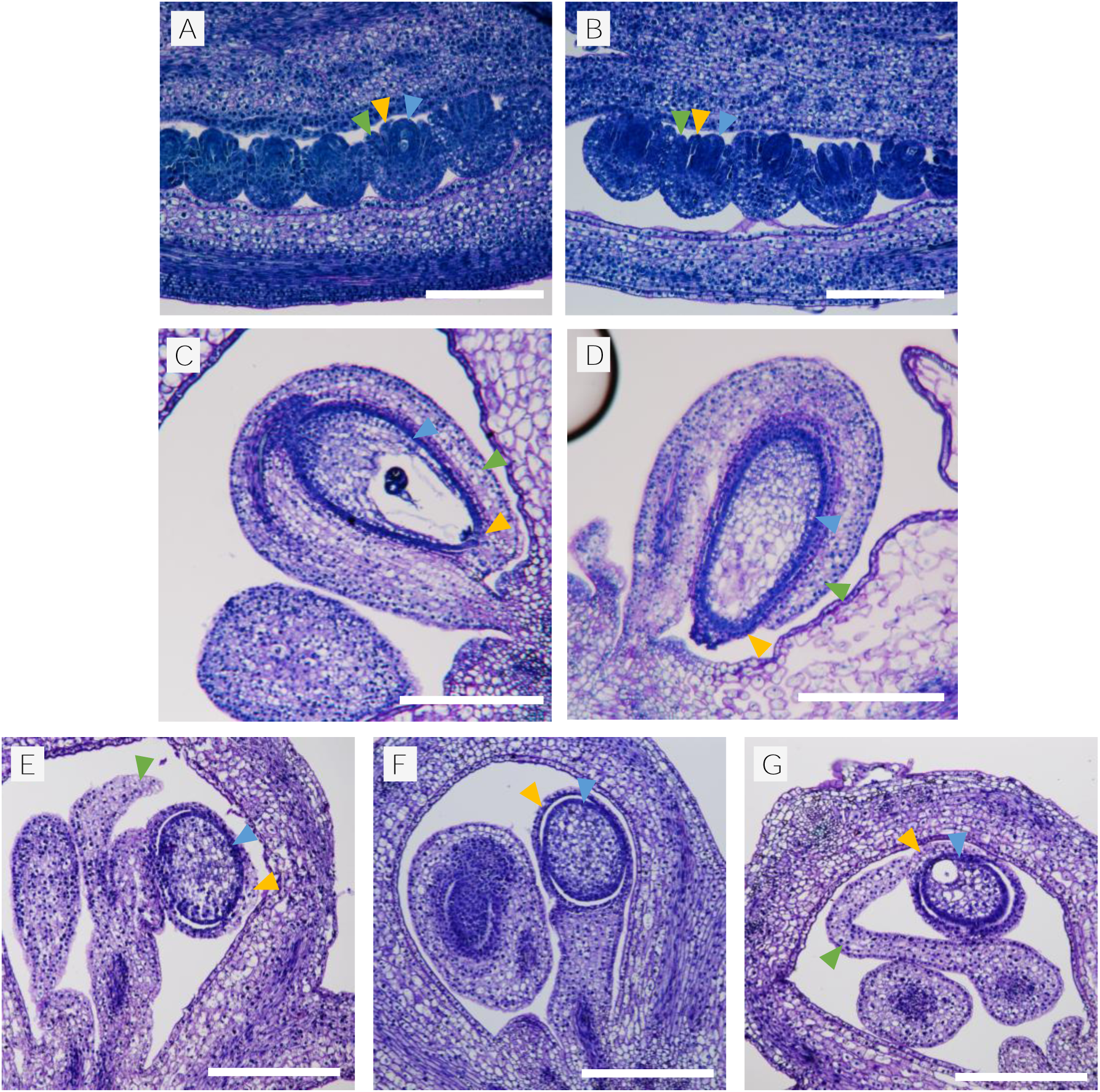
Toluidine blue staining of ovaries and ovules of *NdAG2* inactivated plants after anthesis. (A, B) Longitudinal cross section of 0.8cm floral buds. Scale bar=0.25mm. (A) Mock ovary with apical part on the right. (B) AG2-VIGS ovary with apical part on the left. (C-G) Transversal cross sections of 0.3cm wide gynoecium. Scale bar=0.5mm. (C) Untreated plant. (D) Mock plant. (E-G) Different ovule phenotypes from AG2-VIGS flowers. Green arrow points at outer integument, Yellow at inner integument, and Blue at nucellus. Alt.Fig. 5: Cross sections of *Nigella* gynoecium with an emphasis on ovule defects caused by AG2-VIGS, with subfigures labelled A to G. C is an untreated plant ovule while A and D are Mocks. Ovules defects seem to come from the outer integument in AG2-VIGS but after its initiation.

**Fig. 6:**
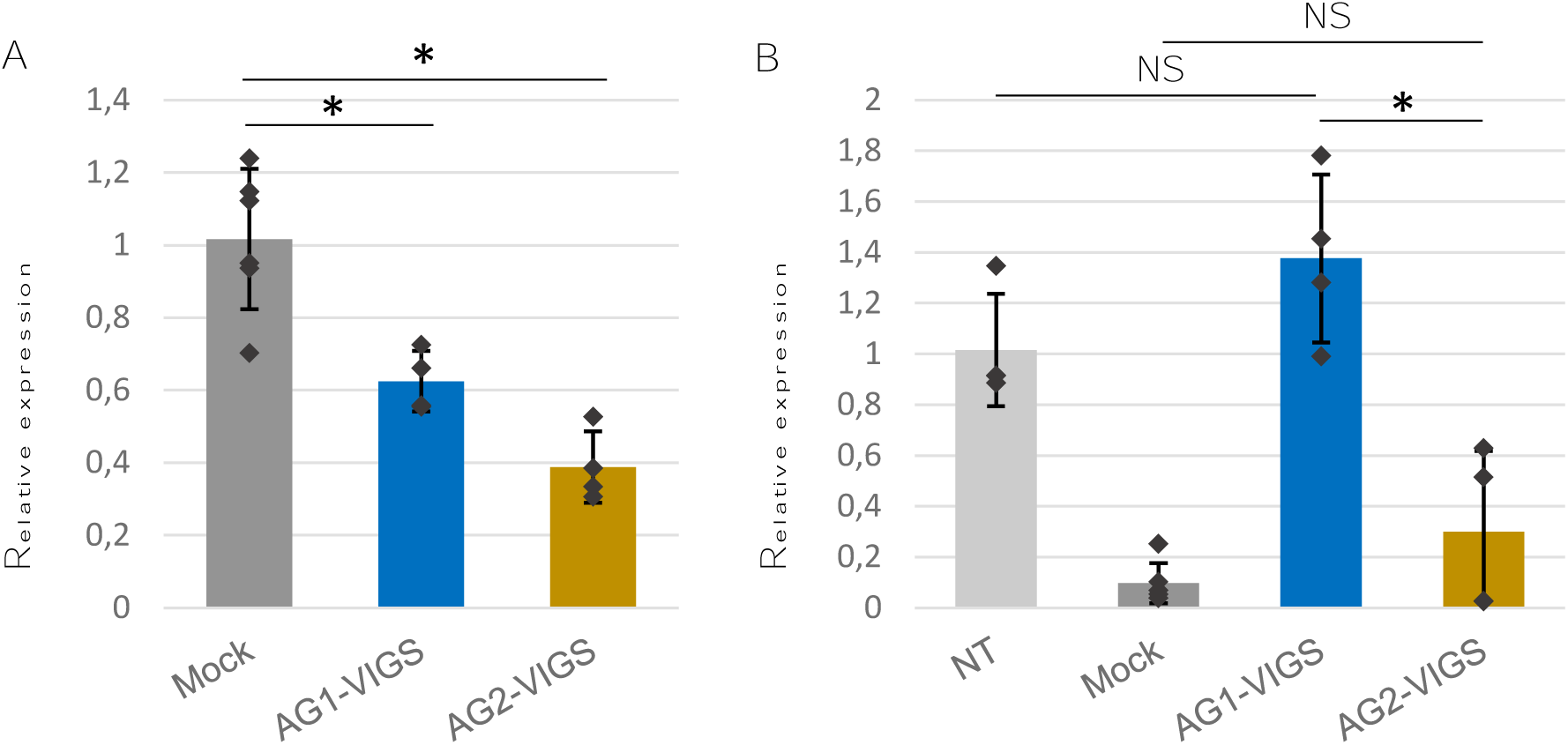
Relative expression of developmental markers in dissected ovaries of 0.7-0.8cm buds of AG1-VIGS and AG2-VIGS plants. (A) *NdINO1* and (B) *NdLFY1* levels in AG1-VIGS (blue) and AG2-VIGS (yellow) silenced ovaries compared to Mocks (dark gray) and young floral buds of untreated plants (light gray). Relative expression was calculated with 2^-ΔΔCq^. Statistical analysis was performed using Wilcoxon Mann Whitney test: * pvalue <0.05, NS: non-significant. Alt.Fig. 6: RT-qPCR of ovule marker genes and flower marker genes in AG1-VIGS and AG2-VIGS with subfigures labelled A displays *NdINO1* levels in AG1-VIGS (middle) and AG2-VIGS (right) and B displays *NdLFY1* levels in AG1-VIGS (middle right), AG2-VIGS (right) and young floral bud (far left). Mock levels are low in comparison.

### *NdAG1* transient inactivation is sufficient to disrupt floral meristem activity and organ identities

To study the function of NdAG1, we specifically inactivated *NdAG1* during flower development. Depending on floral developmental stage at the time of inactivation, different degrees of organ conversion have been observed in AG1-VIGS plants when compared to the Mocks (Fig. 7). More developed plants at timing of injection showed a weak phenotype, with all types of floral organ formed but with subtle morphological changes, such as elongated styles that do not bend at maturity (Fig. 7A, B). Rapidly, the successive flowers to open display in place of a gynoecium, a new bud enclosed in sepaloid-bractoid organs and at the end of a stalk (Fig. 7C, D). In these flowers, stamens show various degrees of conversion into petaloid organs, including hybrid staminoid-petaloid structures (Fig. 7C) or only petaloid organs (Fig. 7D). Finally, the stronger phenotypes consisted of flowers with a full conversion of all sexual organs into sepaloid and petaloid organs with a fade boundary between the two organ types (Fig. 7E, F). All these phenotypes are consistent with the expression profile of *NdAG1* in stamen, carpel and a function in meristem and floral organ identity (Fig. 1B, Supplementary Fig. S2).

**Fig. 7:**
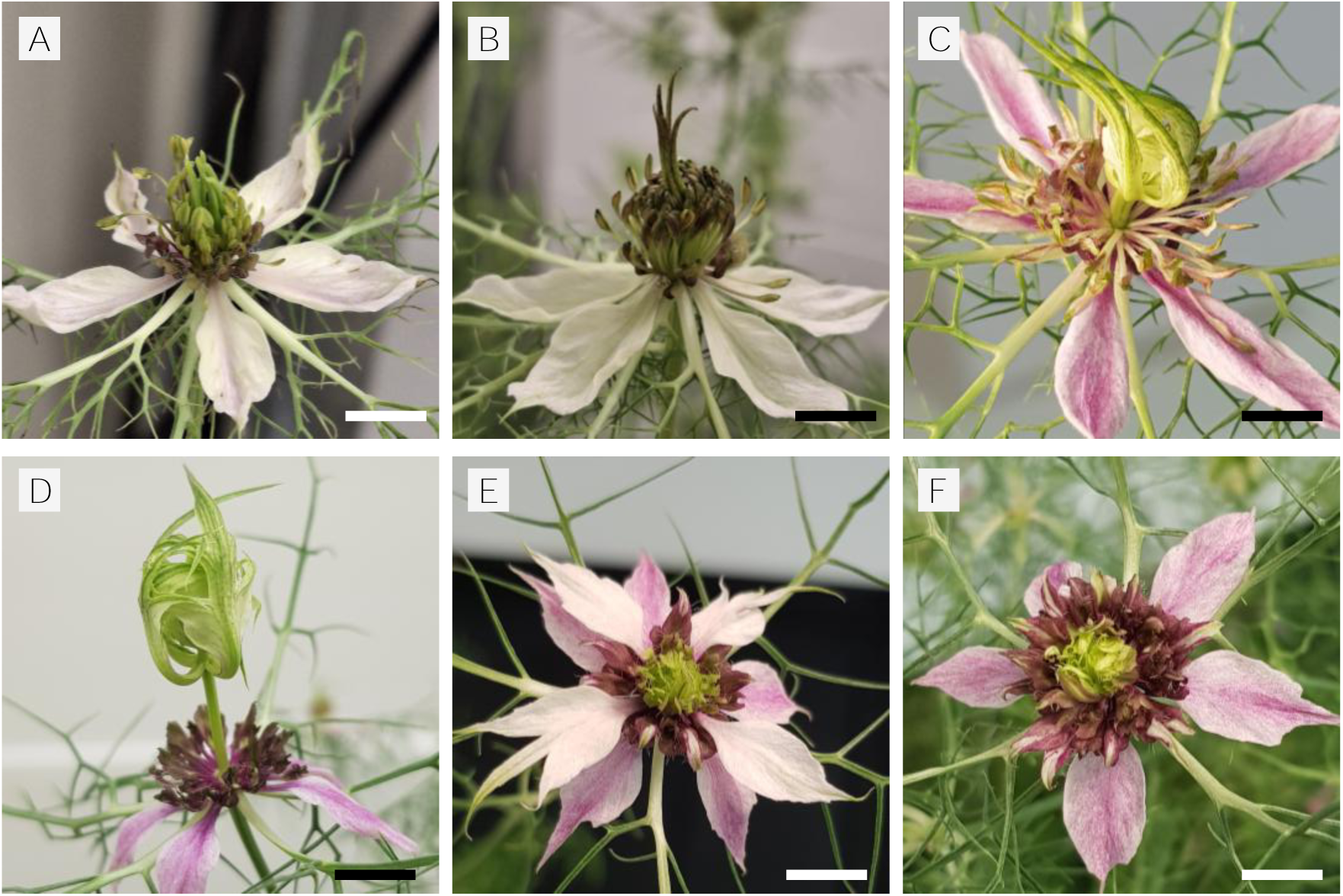
Flower morphology of Mock and AG1-VIGS plants. (A) Mock flower. (B) Flower from AG1-VIGS plants with weak, (C, D) mild and (E, F) strong phenotypes. Scale bar=0.5cm. Alt.Fig. 7: Effects of AG1-VIGS on *Nigella* flower morphology. Subfigures labelled A to F with A as Mock and B to F, a gradient of phenotypes with gradual conversion of stamens and carpels to petals and new flower respectively.

### Silenced *NdAG1* plants reinitiates flowers in place of ovules

Because *NdAG1* was found to be expressed in ovule integuments (Fig. 1C), we next focus on the first flowers that opened after treatment, assuming they corresponded to flower buds that were initiated before silencing, in order to investigate *NdAG1* function during ovule and capsule development. Indeed, their phenotypes correspond to the weakest flower architecture changes (Fig. 8A, B). These AG1-VIGS flowers produced capsules that appeared lighter than the Mock ones with styles remaining straight without any curve towards carpel walls. Dissected capsules revealed that *NdAG1* inactivation generates a spectacular conversion of ovule into flowers along the placenta (Fig. 8C). Toluidine blue staining of histological cross sections of gynoecium further confirmed that the ovules were fully converted into floral primordia (Fig. 8D). The latter give rise to functional flower meristems that produce numerous organ primordia that in turn differentiate into AG1-VIGS like flowers (Fig. 8E).

**Fig. 8:**
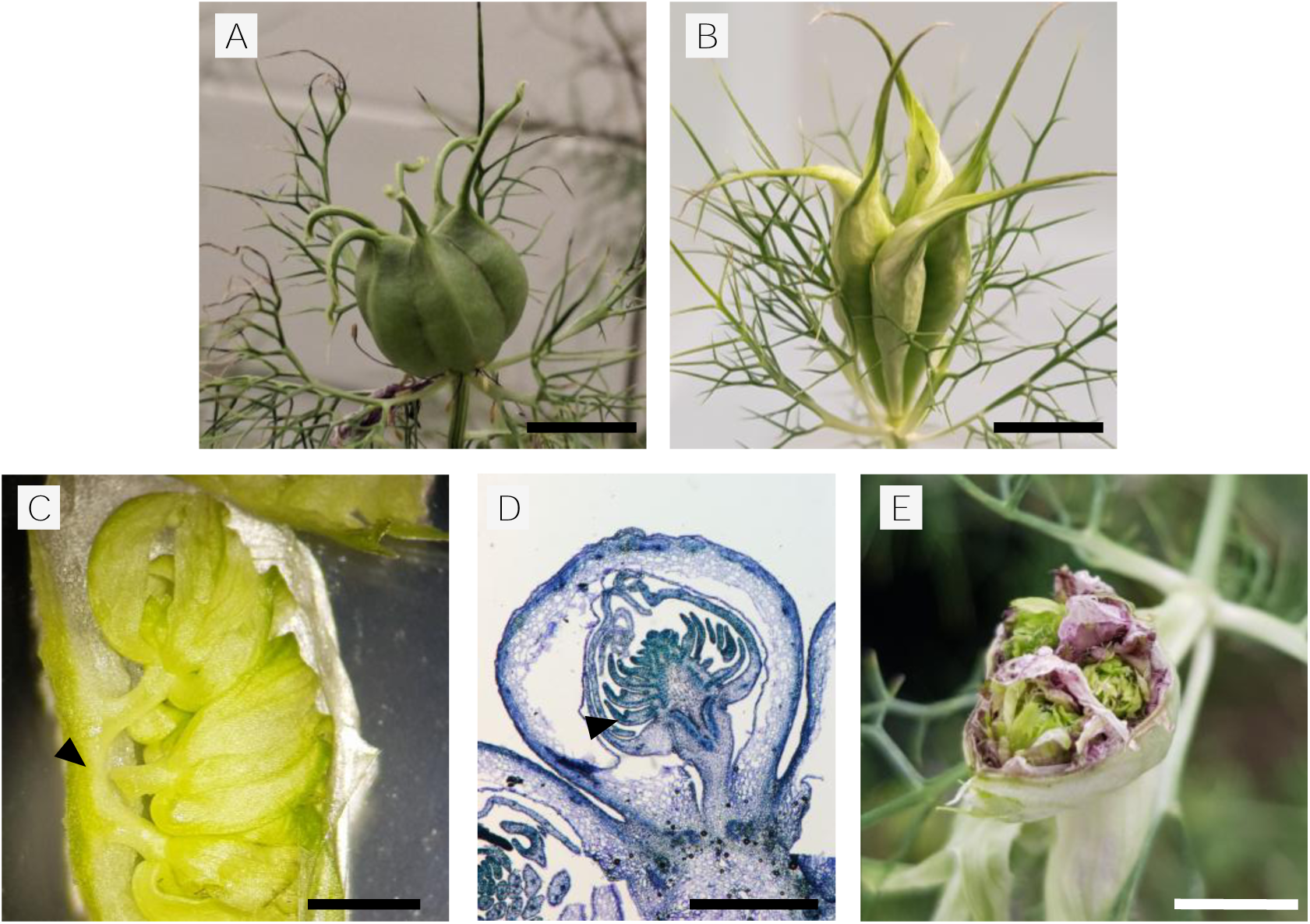
Fruit and seed morphology of AG1-VIGS flowers. (A) Capsule of Mock plant. (B-E) Capsule of AG1-VIGS plants. (C) Capsule opened under the binocular magnifier. Placenta is indicated by the arrow. Scale bar=2.5mm. (D) Toluidine blue staining of transversal cross section of a capsule. An ectopic petal is indicated by an arrow. Scale bar=1mm. (E) Flowers coming out of a ruptured capsule. (A, B, E) Scale bar=1cm. Alt.Fig. 8: Effects of AG1-VIGS on *Nigella* fruit and seed morphology in weak flower phenotypes. Subfigures are labelled A to E with A as Mock. C-D are cross sections of AG1-VIGS carpels and fruit showing conversion of ovules into flowers that end up as fully formed in panel E.

To further confirm the ovule primordia conversion into floral meristem, we analyzed the expression of *LFY* homologs in dissected ovaries or ovary-like organs of Mock and AG1-VIGS plants, respectively. Two *LFY* homologs were identified in *Nigella damascena*, *NdLFY1* and *NdLFY2* and their expression were similar and, unsurprisingly, weak in ovaries of Mocks (Fig. 6B, Supplementary Fig. S3B). However, *NdLFY1* (as well as *NdLFY2*) in AG1-VIGS ovaries were found at an expression level comparable to that of apical buds of young flowers of untreated plants where *LFY* is expected to be expressed at a high level. Moreover, AG2-VIGS plants that do not show any ovule conversion into flower did not show any increase of *NdLFY1* nor *NdLFY2* expression, indicating that LFY increasing is correlated to *NdAG1* inactivation. We also compared *NdWUS* and *NdINO1* expression between the AG1-VIGS and the Mock ovaries. *NdWUS* expression level did not show any significant difference between the two (Supplementary Fig. S3C), while *NdINO1* expression was reduced in the AG1-VIGS ovary-like tissues (Fig. 6A), further confirming that ovule development is disrupted in these plants where flower meristem develops instead.

To confirm that the phenotypes described above are associated with *NdAG1* inactivation, the relative expression levels of the *NdAG* genes were evaluated. *NdAG1* transcript levels decrease about ten times in terminal buds of AG1-VIGS when compared to the Mock (Fig. 3B). We also found that *NdAG2* expression levels also significantly decrease when compared to Mocks (Fig. 3A). Because homologous and divergent 3’-regions have been used to silence each paralog, and proved to be specific for *in situ* hybridization and for *NdAG2* silencing (Fig.1, Supplementary Fig.S1), it is more likely that the *NdAG2* decrease in *AG1*-VIGS is due to its positive regulation by NdAG1 and/or results from carpel and ovule developmental defects. This is consistent with the loss of carpel fusion that is observed in both *NdAG1* or *NdAG2* inactivation (Fig. 2 and Fig. 8B, D).

## DISCUSSION

Gene duplications followed by sequence divergence have shaped the history of the *AG* subfamily in flowering plants. To explore these events in Ranunculaceae, we have transiently inactivated the two *N. damascena AG* paralogs independently at bolting stage. Phenotypic analyses and molecular indicators revealed subfunctionalization of the *AG* genes in this species. This, combined with the particularity of the Ranunculaceae, which lacks an AGL11 lineage, enabled us to uncover unprecedented functions of *AG* genes in angiosperm using VIGS inactivation.

### *AGAMOUS* and meristem determination in Ranunculaceae

Early *NdAG1* inactivation led to the conversion of stamen into petals and carpels into a new flower, thus indicating that NdAG1 functions in both stamen and carpel identity, and meristem determination as well (Fig. 7). The expression of *NdAG2* lately in the floral meristem questioned about its function in floral meristem (Wang *et al*., 2015). Our results suggest that NdAG2 might not be involved in carpel identity but rather in carpel development, as strong *NdAG2* inactivated flowers continued to produce carpels even in early inactivation (Fig. 2). Our results are consistent with that obtained in *Thalictrum thalictroides*, another Ranunculaceae species belonging to another subfamily of Ranunculaceae, where *ThtAG1* but not *ThtAG2* was shown to be involved in floral meristem determination and reproductive organ identity (Galimba *et al*. 2012, Galimba *et al*., 2015). Nevertheless, these results contrast with an earlier study, in which a double inactivation of *NdAG* was necessary to observe any phenotypic changes (Wang *et al*., 2015). These differences might be explained by the use of an inbred *Nigella* line which reduces the variation of genetic background, thereby improving VIGS efficiency, as well as injection into the stem, a method that gives rather healthy plants and reproducible phenotypes.

In our experiments, we observed the production of extra carpels in strong phenotypes of AG2-VIGS plants (Fig.2 C, D, G, J). Whether extra carpel originated from transformed stamens, due to a shift in the stamen-to-carpel boundary, or from a delayed meristem termination caused by prolonged expression of *WUSCHEL* (*WUS*), is yet to be deciphered. In angiosperm, a complex negative feedback network involving AG puts an end to *WUS* expression, leading to floral meristem termination. This feedback loop seems to be deeply conserved (Liu *et al*., 2011; Zhu *et al*., 2018; Min and Kramer, 2023). Hence, we could hypothesize that the late accumulation of NdAG2 might participate in the ending of the floral meristem to allow proper carpel development in *N. damascena*. NdAG1 on its side could function in initiating carpel primordia while controlling meristem termination as observed in *Arabidopsis*. Therefore, the increase of *NdAG1* levels observed in AG2-VIGS buds (Fig. 3B) might explain the limited number of extra carpels formed despite the absence of *NdAG2*. Overall, our data indicate that floral meristem determination might be ensured by both paralogs or even mainly by *NdAG1* and not solely by *NdAG2*.

*NdAG2* inactivation led to carpel fusion defects often, but not always, associated with unsealed carpel margins revealing the ovules (Fig. 2). Although we cannot exclude that the two defects result from distinct mechanisms, we can hypothesize that unsealed carpel margins could be a consequence of changes in mechanical forces during carpel development caused by the reduced lateral carpel fusion. The molecular networks behind carpel fusion are still not fully understood, although they seem to involve an interplay between transcription factors and hormonal signaling (Reyes-Olalde *et al*., 2023; Caselli *et al*., 2025; Jung *et al*., 2025). However, members of the AG subfamily have previously been shown to play an important role in this process in many species. Mutations in the maize homologs of *AG* genes result in the formation of extra carpels that fail to fuse into a functional silk (Schmidt *et al*., 1993; Mena *et al*., 1996). Furthermore, in *Arabidopsis*, an increased number of unfertilized ovules and septum defects were observed when combining the *stk* mutant with *cesta*, a basic Helix-Loop-Helix transcription factor-encoding gene (Di Marzo *et al*., 2020). Similarly, VIGS experiments of *SHP* in tobacco also resulted in incomplete carpel fusion (Fourquin and Ferrándiz, 2012). Therefore, *AG* gene function in carpel fusion seems to be conserved in angiosperms.

### AGAMOUS and ovule formation in Ranunculaceae

We found that both *NdAG1* and *NdAG2* are expressed in the ovule with expression being restricted to integuments and whole ovule, respectively (Fig. 1C, F). In *Thalictrum thalictroides*, both *ThtAG1* and *ThtAG2* have also been found to be expressed in ovules with high expression in integuments, as is *NdAG1* (Galimba and Di Stilio, 2015). *NdAG2* silenced plants showed abnormal ovules with proliferating tissues instead of a proper integument, suggesting that it plays an important role for outer integument differentiation during ovule development. We were also able to observe carpel-like structures protruding from the outer integument in AG2-VIGS ovaries (Fig. 4C, Fig. 5E, F, G). Interestingly, *ThtAG2* inactivation in *Thalictrum* also led to partial conversion of ovule into a carpel-like structure, although they do not originate from the integument but the nucellus (Galimba and Di Stilio, 2015). Because *NdAG1*, a carpel identity gene, overaccumulates in Nigella AG2-VIGS, we can hypothesize that *AG2* in both species might prevent the conversion of ovule into carpel-like tissues.

In *Arabidopsis*, the asymmetric development of the ovule outer integument depends on a tight control of the quantity of *INO* transcripts in the adaxial part of the chalaza (Meister *et al*., 2002; Skinner *et al*., 2023). It is also thought that asymmetric growth of outer integument is responsible for ovule anatropy (Yamada *et al*., 2003). We found that one of the two *NdINO* homolog had a significantly reduced expression in ovaries of the AG2-VIGS flowers, that often displayed aberrant outer integument growth and loss of anatropy (Fig. 5D-G, Fig. 6A). Altogether, these results suggest that NdAG2 is a positive regulator of *NdINO1* expression and is necessary to allow proper outer integument development and ovule orientation. When considering *NdINO1* expression in AG1-VIGS ovaries, its decrease is less pronounced (Fig. 6A) than in AG2-VIGS. Interestingly, *NdAG2* expression also decreased when *NdAG1* was inactivated (Fig. 3D). Thus, there is likely a positive correlation between *NdAG2* and *NdINO1* expression profiles in ovaries. On the contrary, when *NdAG2* is inactivated, there is a negative correlation between *NdAG1* and *NdINO1* expression (Fig. 3B, Fig. 6A). Overall, our data suggest that NdAG1 might be a positive regulator of *NdAG2* expression which in turn would negatively regulates *NdAG1* expression and positively regulates *NdINO1* to allow proper outer integument development in ovule. Indeed, negative feedback between *AG* paralogs as a way to ensure proper plant reproduction has been previously reported in snapdragon and tobacco (Davies *et al*., 1999; Fourquin and Ferrándiz, 2012).

### AGAMOUS as a negative regulator of ovule-to-flower meristem switch

Thanks to the VIGS, we were able to reveal a previously undescribed role of AG in ovule development. Indeed, *NdAG1* inactivation at a late flower developmental stage resulted in ovule conversion into flowers as observed in strong AG1-VIGS phenotypes (Fig. 8). Because *AG* genes are also involved in meristem determination and carpel identity and development, knock-out approaches, that was often used in previous studies, were presumably not appropriate to observe such phenotypes. Additionally, functional redundancy between genes of the AG and AGL11 lineages in these species might prevent from revealing such functionality. Interestingly in *Eschscholzia californica*, no ovule conversion into flower were observed when the two *AG* genes or *STK* gene alone were inactivated using VIGS (Yellina *et al*., 2010; Lotz *et al*., 2024). Hence, the lack of AGL11 lineage genes combined with the subfunctionalization of the two *NdAG* genes probably allowed the observation of ovule to flower switch in *Nigella* AG1-VIGS. Such a phenotype was not reported in AG1-VIGS experiments performed in *Thalictrum*, presumably because the study focused on the control of flower meristem determination rather than the subsequent developmental stages (Galimba *et al*., 2012).

The next step will be to gain insight into the molecular network that prevents such conversion and how *AG* genes are involved. It is noteworthy that a similar phenotype was previously observed in a dominant negative mutant of the *MINI ZINC FINGER (MIF)* homolog *INHIBITOR OF MERISTEM ACTIVITY* (*SlIMA*) in tomato (Bollier *et al*., 2018a). *SlIMA* was shown to be an important regulator of flower and ovule development in tomato and to be necessary for floral meristem termination in both *Arabidopsis* and tomato (Sicard *et al*., 2008; Bollier *et al*., 2018b). The latter study showed that SlIMA and its *Arabidopsis* homolog MIF2 interact with TOPLESS (TPL) and KNUCKLES (KNU) to inhibit *WUS* expression and terminate the floral meristem. In turn, WUS is a transcriptional activator of *TPL* expression in the meristem (Busch *et al*., 2010). Bollier *et al*. also showed that both *KNU* and *MIF2* are induced by AG in both species. Altogether, these studies strongly suggest that *MIF* genes expressed in ovule primordia and floral meristem are under the control of the *AG* genes to inhibit *WUS* expression. Although we did not observe any significant increase in *WUS* expression in AG1-VIGS ovaries (Supplementary Fig. S3C), we cannot exclude that such mechanism might also be conserved in *Nigella*. High signal variation inherent to the VIGS technique, combined with the limited number of cells expressing *WUS*, might be a limitation that cannot be overcome. In addition, in *Arabidopsis*, *WUS* is expressed in both floral meristem and ovule nucellus (Lenhard *et al*., 2001; Gross-Hardt *et al*., 2002), making its variation of expression complex to interpret. Nevertheless, it should be noted that a MIF-like protein was found in in *N. damascena* floral transcriptome (Deveaux *et al*., 2021), sharing 66% and 79% of similarity with *SlIMA* and *MIF2,* respectively. Hence, how and if the loss of function of the *AG1*/*SlIMA* homologs could turn ovule primordium into floral meristem in *N. damascena* is yet to be understood.

How *LFY* integrate in these regulatory loop remains elusive. Indeed, *LFY* activation is well documented, while the mechanism of its extinction is poorly documented even in *Arabidopsis*. Interestingly, in soybean, the MADS-box *GmFRUITFUL (FUL)* was shown to be a negative regulator of *TPL,* which is a repressor of *LFY* expression, to allow floral transition in short day conditions (Sun *et al*., 2021). If such mechanism is conserved between floral meristem and ovule primordia, we could hypothesize that AG prevents ovule primordia reversion to floral meristem by activating a repressive complex that integrates TPL.

Alternatively, *FUL-like* genes could also be considered as putative regulators of ovule identity. In *Arabidopsis*, *APETALA1* (*AP1*), a positive regulator of *LFY* expression, is a floral identity gene that is known to be repressed by AG (Parcy *et al*., 1998; Liljegren *et al*., 1999). Although, no *AP1* ortholog exists in *N. damascena*, an *AG-Like 6* (*AGL6*) homolog and two *FUL-Like* genes are expressed in flower buds (Deveaux *et al*., 2021). Interestingly, all members of the AP1/FUL MADS-box subfamily are essential for the initiation and regulation of flowering in tomato, and *AGL6-Like* genes are found expressed in the inner integument of ovules of Poaceae (Reinheimer and Kellogg, 2009; Jiang *et al*., 2025). Again, if such regulatory interaction is conserved between floral meristem and ovule primordia, *AGL6-Like* and *AP1/FUL-Like* could be good candidate genes, whose activation could occur in absence of AG and turn ovule primordia into flower meristem in *Nigella*. At the evolutionary scale, it will be interesting to study the conservation of the mechanism preventing ovule conversion into floral meristem in angiosperm.

## SUPPLEMENTARY DATA

Supplementary Table S1 is a table indicating the primers that were used for the different experiments.

Supplementary Figure S1 is a scheme of *NdAG1* (top) and *NdAG2* (bottom) transcripts with position of intron sites and the location of hybridization of the primers used in this study.

Supplementary Figure S2 shows the expression profile of *NdAG1* and *NdAG2* in the floral organs of dissected 0.8cm wide buds of *Nigella*.

Supplementary Figure S3 shows the accumulation of *NdLFY2* and *NdINO2* in the different VIGS by RT-qPCR.

## ACKNOWLEDGEMENTS

The authors thank the IDEEV greenhouse team for plant management and Patrick Laufs for providing the TRV plasmids.

## AUTHORS CONTRIBUTION

CC, YD: conceptualization; CC, AR, MLG: investigation; NCeS, MLG: resources, CC, YD: visualization and writing original draft; CC, YD, NCeS, CD: reviewing and Editing; YD: supervision

## DATA AVAILABILITY

No new primary data support this study

## ABBREVIATIONS

AG: AGAMOUS
AGL11: AG-Like 11
STK: SEEDSTICK
SHP: SHATTERPROOF
PLE: PLENA
FAR: FARINELLI
INO: INNER NO OUTER
LFY: LEAFY
WUS: WUSCHEL
VIGS: Virus Induced Gene Silencing
PDS: PHYTOENE DESATURASE
IMA: *INHIBITOR OF MERISTEM ACTIVITY*
MIF: MINI ZINC FINGER
AP1: APETALA1
FUL: FRUITFUL
AGL6: AG-Like 6
KNU: KNUCLES
TPL: TOPLESS

