## Supplementary figures and table for "*NdAG1* but not *NdAG2* inactivation induced ovule-to-flower switch in *Nigella damascena*"

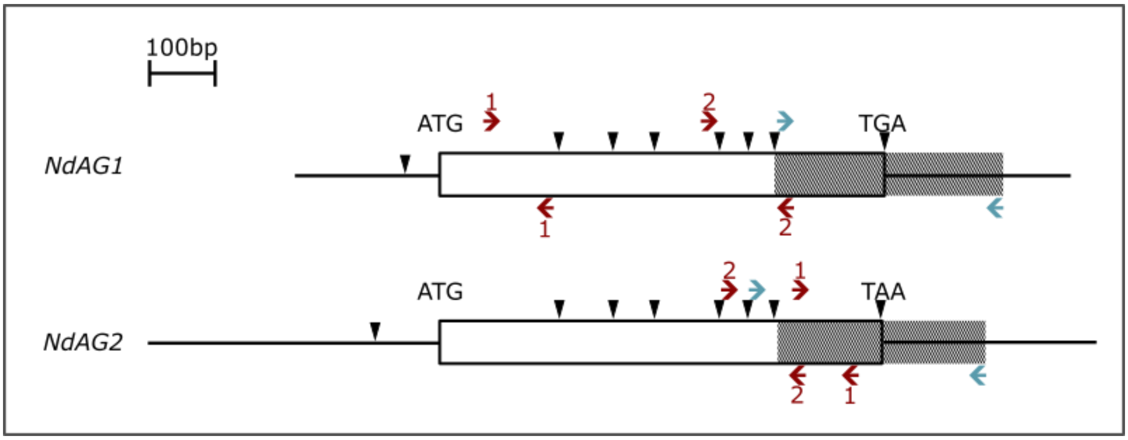


Supplementary figure 1: *NdAG1* and *NdAG2* structure and primers hybridization. Solid line shows UTR regions and rectangle shows CDS. Black triangles indicate the position of introns relative to primers indicated by arrows, with red being qPCR primers and blue being in situ primers used to amplify the region, which served for making the probes. The dashed regions correspond to VIGS targeted regions, with 87.5% identity between paralogs (reciprocally). Scale bar indicates 100bp.

*NdAG1* and *NdAG2* relative quantification in dissected organs was done using AG1-qF1/AG1-qR1 and AG2-qF1/AG2-qR1 primers with three biological replicates. AG1-VIGS and AG2-VIGS were validated using AG1-qF2/AG1-qR2 and AG2-qF2/AG2-qR2 primers that were selected to amplify paralog-specific region of full-length transcripts. For *NdTIP41*, *NdAG1* and *NdAG2* specific primers, the efficiency was calculated by the 100 x (10-1/slope -1) formula based on four-point cDNA dilutions without not-diluted cDNA: 103.1% for *NdTIP41*, 97.8% for AG1-qF2/AG1-qR2, and 98.5% for AG2-qF2/AG2-qR2. For the $2^{-\Delta\Delta Cq}$ analysis, the difference to the Mock mean was calculated for each plate to reduce plate-dependent technical variation except for *NdLFY1* and *NdLFY2*, for which the difference was calculated to the mean $\Delta Cq$ of young untreated buds.

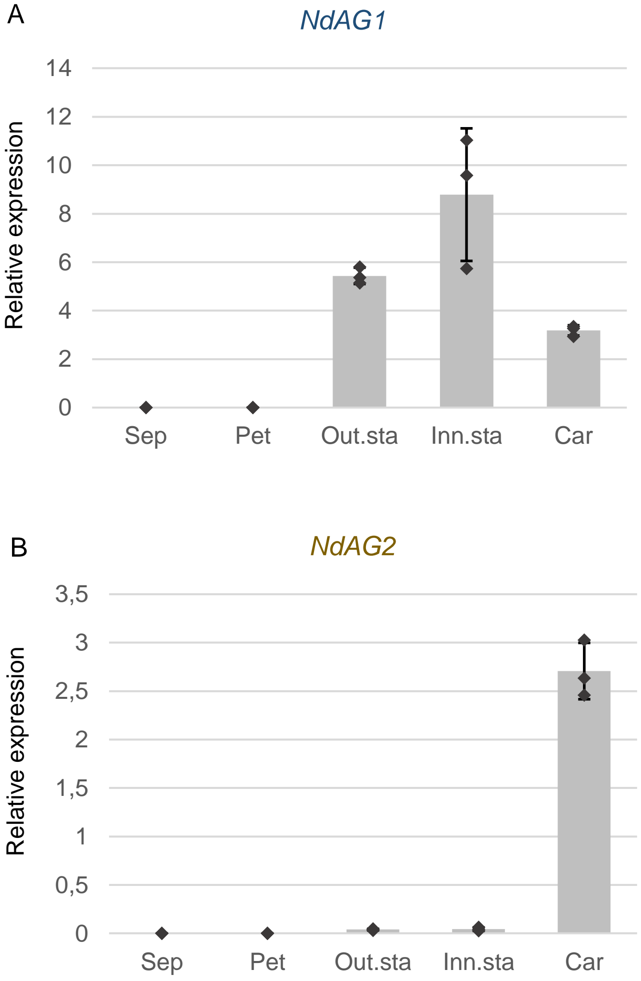


Supplementary figure 2: Expression profile of *NdAG1* (A) and *NdAG2* (B) in the floral organs of dissected 0.8cm wide buds of *Nigella*. Sep sepals, Pet petals, Out.sta outer stamen, Inn.sta inner stamen, Car carpels. Three replicate was done for each organ. Relative expression was calculated with $2^{-\Delta Cq}$.

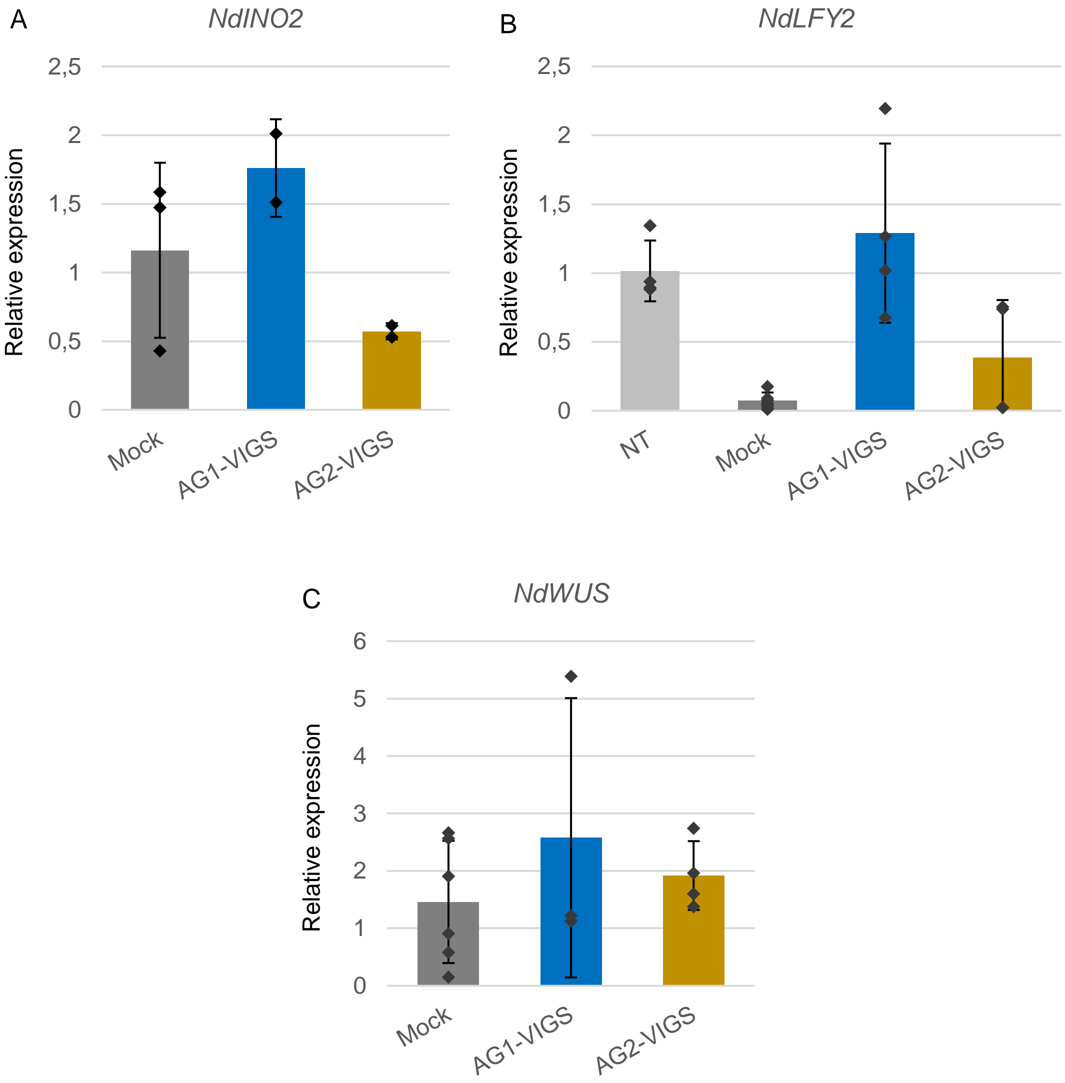


Supplementary figure 3: accumulation of *NdLFY2, NdINO2* and *NdWUS* in AG1-VIGS (blue) and AG2-VIGS (yellow) compared to Mocks (gray). (A) *NdINO2* levels. (B) *NdLFY2* levels relatively to young floral buds of not treated plants (light gray). (C) *NdWUS* levels. For *NdINO2*, four Mocks, three AG1-VIGS and three AG2-VIGS were analyzed. For *NdLFY2* and *NdWUS*, six Mocks, four and three AG1-VIGS respectively, and four AG2-VIGS were analyzed. For *NdLFY2*, three young buds were used. Relative expression was calculated with $2^{-\Delta\Delta Cq}$.

| **Experiment** | **Name** | **Sequence** |
| --- | --- | --- |
| **qPCR** | AG1-qF1 | AAGCGTAGAAATGGTTTGCTC |
| | AG1-qR1 | TCATAAAGACGACCcctgct |
| | AG2-qF1 | TGCCTGGGAATGAATACGA |
| | AG2-qR1 | TGTTGGGTTTTGGAGTCAGATAA |
| | AG1-qF2 | ACAGGTATTAGCAAAATCAGATCCAAG |
| | AG1-qR2 | TGTTGGGTTCTTTCATTCTCAGC |
| | AG2-qF2 | GATGTTGTTGGCCGAGATTGAG |
| | AG2-qR2 | CAGGCAGTGAGTTCAAGTGTTG |
| | INO1-qF | TCCCCTTCTCTCTCTCTCTCTTT |
| | INO1-qR | GCTGGCTTTTTGTTCTCTTTC |
| | MON1-qF | AGGGAAGATTGACGAAGAGG |
| | MON1-qR | GCTGAACCACACCATTACGA |
| | LFY1-qF | CCAATCAAGTCTTCAGATATGCAATCG |
| | LFY1-qR | ACCCCAACATTCTCTCCTCTTTC |
| | TIP41-qF | TGAAGCAAGCAGCAAGAGAG |
| | TIP41-qR | TTGGAGTGAGTTGAGAATGGA |
| | LFY2-qF | AATGTTGGGGAATGGAGGCA |
| | LFY2-qR | TTGGAGAGGAGAGGATGAGCA |
| | INO2-qF | AAGGAATCAAACCACCACAAA |
| | INO2-qR | GAACACTCACCGCAAGAACA |
| | WUS-qF | GGAGGGAGTAGGGAGGATGA |
| | WUS-qR | TGGGAGAGAGTGGTTAGTGATTT |
| **In situ** | AG1_IS-F (Wang et al. 2015) | GCTGAGAATGAAAGAACC |
| | AG1_IS-R (Wang et al. 2015) | CCTGGAGCTTTACTAAACAG |
| | AG2_IS-F (Wang et al. 2015) | GGAGATTGACTTGCATAATG |
| | AG2_IS-R (Wang et al. 2015) | GGACGTCAAATATACCTAATC |
| | SP6 | ATTTAGGTGACACTATAG |
| | T7 | TGTAATACGACTCACTATAGGGC |
| **VIGS** | PDS-vigs-F | atctagaCTTCAACTTTTCGTACTTCTCCTCG |
| | PDS-vigs-R | aggatccGCATTGCAAAAATCATAGAATGTTCCT |
| | AG1-vigs-F (Wang et al. 2015) | aaggatccaATTGCTGAGAATGAAAGAACC |
| | AG1-vigs-R (Wang et al. 2015) | atggtacctTCCTGGAGCTTTACTAAACAG |
| | AG2-vigs-F (Wang et al. 2015) | aactcgagCTGACGTCAAATATACCTAATC |
| | AG2-vigs-R (Wang et al. 2015) | aaggtaccAATGAGAACGAGCGAGCCCAAC |

Supplementary table 1: Primers used for the different experiments. How the primers hybridize onto *NdAG1* and *NdAG2* transcripts is shown in Supplementary figure 1.
